# Nitrate availability mediates protein interactions at the Rnf complex and energy metabolism in *Clostridium ljungdahlii*

**DOI:** 10.64898/2026.12.28.777103

**Authors:** Kim E. Rennhack, Mirita Franz-Wachtel, Iris Koch, Brigitte Sailer, Christian-Marco Klask, Bastian Molitor, Boris Macek, Katharina Hipp, Largus T. Angenent

**Author notes:** Corresponding author: Correspondence to Prof. Dr. Largus T. Angenent University of Tübingen, Environmental Biotechnology Group Schnarrenbergstraße 94-96, D-72076 Tübingen, Germany.

## Abstract

For acetogenic bacteria, the Wood-Ljungdahl pathway (WLP) is a crucial pathway that channels C1 substrates toward the production of multi-carbon products, achieving energy conservation through an ATP synthase that is driven by a proton motive force. For *Clostridium ljungdahlii*, the required gradient is sustained by the proton-translocating *Rhodobacter* nitrogen fixation (Rnf) complex at the cell membrane. Using interactomics, we uncovered a higher-order Rnf network that includes a strong association between RnfC and pyruvate formate lyase (PflB). This network interacted with the energy generation-related enzymes, acetaldehyde alcohol dehydrogenase (AdhE) and hydroxylamine reductase (Hcp). Nitrate supplementation led to: **(1)** the reorganization of the higher-order complex architecture; **(2)** a highly significant reduction in the WLP; and **(3)** a morphological cell disruption, dependent on the carbon source. These insights reveal an expanded role for the Rnf complex in the central energy metabolism and environmental adaptation.

## Main

The microbial way to survive and gain the most benefit from environmental changes is recurrent cell adaptation. Even a few external changes can have a major effect on the cell such as modifications to gene-level expression and protein content and shifts within the molecular regulation systems, pathways, organelles, the cell wall, biofilm production, and motility^1^. Microbes have the ability to adapt fundamentally to support life in specific niches. Acetogenic bacteria occupy ecological niches devoid of oxygen in various environments, including soils, surface waters, hot springs, and the gastrointestinal tracts of animals. However, these acetogens are also able to generate biotechnologically valuable chemicals and fuels *via* bioreactor processes under diverse conditions^2–5^.

To accomplish this, acetogens, such as the model microbe *Clostridium ljungdahlii,* can catabolize either organic substrates (glucose, fructose, and alcohols) or inorganic substrates. For the latter, hydrogen (H_2_) and carbon monoxide (CO) serve as electron donors and carbon dioxide (CO_2_) as an electron acceptor. Utilization of inorganic substrates occurs through the Wood-Ljungdahl pathway (WLP), which provides acetyl-coenzyme A (acetyl-CoA) to facilitates the synthesis of cellular carbon and for reductive energy conservation^4,6,7^. For heterotrophic conditions, the gain of adenosine triphosphate (ATP) occurs *via* substrate-level phosphorylation (SLP) during the reductive acetate synthesis in a ratio of 4:1 ATP to hexose that is converted into three molecules of acetate. For autotrophic conditions, during the synthesis of acetyl-CoA one ATP_SLP_ is consumed by formate activation, and another one is produced by the synthesis of acetate, which leads to no net gain of ATP^3^. The necessary cellular ATP gain is achieved by a chemiosmotic mechanism at the membrane level. Some acetogens, such as *Moorella thermoautotrophica* and *Clostridium aceticum*, generate an electrochemical proton gradient by an electron transport chain *via* cytochromes and quinones, which leads to the synthesis of ATP by an ATPase (F_1_F_0_-type). In comparison, *C. ljungdahlii* possesses no cytochromes or quinones and still reaches a high proton gradient across the membrane to drive the ATPase. Very likely, this gradient is produced by the translocation of H^+^ with the *<u>R</u>hodobacter* nitrogen fixation (Rnf) complex^2,8,9^. The Rnf complex is a ferredoxin:NAD^+^ oxidoreductase that is encoded by an operon of six genes *rnfCDGEAB*, which all encode a single subunit within the complex^8,10^. Electron transfer occurs between subunits. For example, the RnfB subunit uses reduced ferredoxin in an oxidation step for the reduction of NAD^+^ to NADH at the RnfC subunit^8^. Many studies with different microbes have demonstrated the diversity in functionality, complexity, and the relationship to conserving energy in the cell through the coupling of the proton-translocating ATPases^10–15^.

Previous studies with *C. ljungdahlii* have shown high metabolic flexibility and diversity in energy conservation under different environmental conditions. Changes at the proteome, transcriptome, and metabolome levels highlighted the ability to fine-tune the regulation mechanism during the process of environmental adaptation^16–19^. Besides the conversion of organic or inorganic carbon, acetogens use a broad range of electron acceptors and donors^3^. *C. ljungdahlii* can use nitrate as an alternative electron acceptor, which has a higher redox potential in comparison to CO_2_^20^. Different studies have shown the interface between nitrate reduction and energy metabolism in anaerobic microbes, postulating the functionality of anaerobic respiration in a primitive form^21^.

To investigate the impact of nitrate, experiments with *M. thermoacetica*^20^, *Clostridium perfringens*^21^, and *C. ljungdahlii*^22–24^ demonstrated an increase in bacterial biomass and ATP generation both heterotrophically and autotrophically. On one hand, experiments with the addition of nitrate to *M. thermoacetica*^20^ led to an inhibition of the WLP and to *Clostridium thermoaceticum*^25^ to a repression of the reductive acetyl-CoA pathway even under heterotrophic conditions. On the other hand, experiments with *C. ljungdahlii* indicated a non-inhibition effect autotrophically^22^. Therefore, the impact of nitrate on energy metabolism, particularly for the WLP, is a matter of controversy. In addition, nitrate has a broad-ranging effect on bacterial cells. Previous studies have shown that nitrate supplementation to *Pseudomonas aeruginosa* under anaerobic conditions leads to stress-induced cell elongation (*i.e.*, nitrate stress), which can be compensated by vitamin B_12_ supplementation^26,27^. Therefore, the physiological effect of nitrate is also evident in cell morphology, not just in energy metabolism.

## Results

### Genetically modified *C. ljungdahlii* cells for Omics-based studies

The quantitative affinity purification coupled to mass spectrometry (q-AP-MS) interactomic approach is widely used for investigating possible bait-prey interactions in analyzing protein networks^28–31^. Therefore, we established this quantitative method for *C. ljungdahlii* to gain deeper insights into its protein machinery for energy generation in the presence of nitrate. We mainly focused on the protein network at the Rnf complex in the absence and presence of nitrate. Within this scope, the NAD^+^/NADH-target subunit RnfC (CLJU_11360) caught our interest as a potential bait for interacting with proteins involved in nitrate assimilation and energy generation (**Fig. 1a**).

**Fig. 1.**
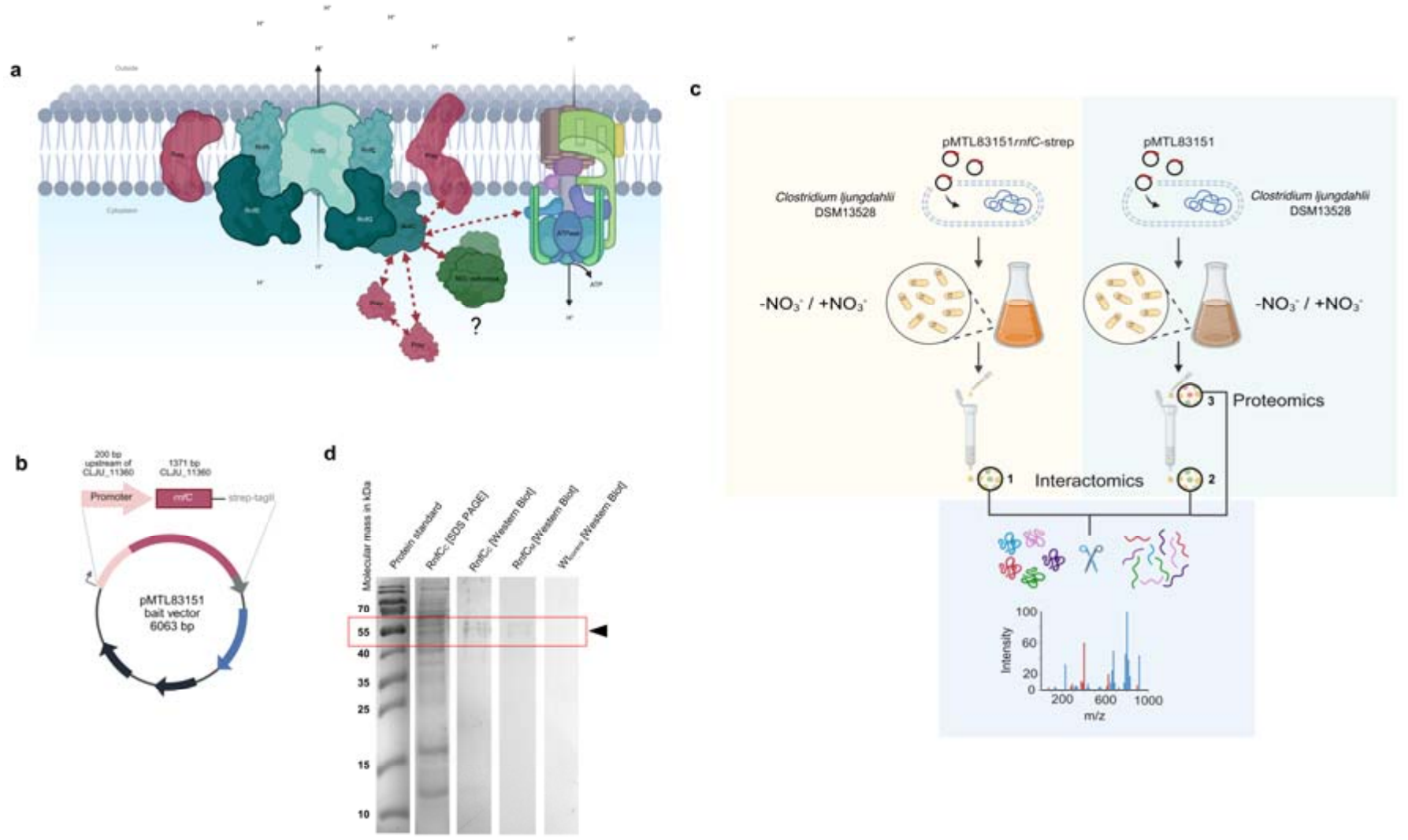
Heterotrophic *C. ljungdahlii* interactome and proteome in the absence and presence of nitrate. **a**, The model describes the proteins interacting with the RnfC bait protein of the Rnf complex in *C. ljungdahlii,* with a particular focus on interaction partners of the protein machinery involved in energy generation, based on observed increased ATP production and enhanced bacterial growth under nitrate supplementation. **b,** Based on the suitable clostridia pMTL83151 shuttle vector (4,476 bp), the bait gene sequence of *rnfC* (CLJU_11360) (red) without the stop codon, the native *rnf* promoter region in 200 bp upstream of CLJU_11360 (pink), and the C-terminal Strep-tagII sequence (grey) were assembled *via* BamHI-HF^®^/SacI-HF^®^ restriction sites using the NEBuilder^®^ HiFi DNA Assembly. **c,** The final bait construct of 6,063 bp was transformed into the *E. coli* ST18 (S17 λpir Δ*hemA*) donor strain and transferred by conjugation into the recipient strain *C. ljungdahlii* DSM 13528. Likewise, a plasmid transfer of the empty vector to generate a *C. ljungdahlii* pMTL83151 control strain was performed for interactomics and utilized for proteomics. The different clostridia cultures were heterotrophically grown under anaerobic conditions in the absence and presence of nitrate and underwent a co-purification of the RnfC bait protein to capture possible interaction partners. Proteins in the elution fraction (after purification, interactomics, q-AP-MS) and in the cell-free lysate (before purification, proteomics) were identified *via* LC-MS/MS. **d,** The SDS-PAGE showed several protein bands in the RnfC elution fraction after the affinity chromatography purification of the cell-free lysate of *C. ljungdahlii* pMTL83151*rnfC*-StrepII (RnfCc [SDS-PAGE]). For bait protein identification, elution fraction from the cytosol and membrane, separately purified, were used to identify RnfC *via* Western blot (RnfCc [Western blot] and RnfC_M_ [Western blot]). The *C. ljungdahlii* pMTL83151 underwent a similar protein purification procedure and the elution fraction served as a negative control. After the chromogenic reaction, a band of a strep-tagged protein with a size of approximately 55 kDa became visible, which remained absent in the control lane (Wt_control_ [Western blot]). Gels and blots were processed in parallel. Figures **a**, **b**, and **c** were created with BioRender.

For our q-AP-MS/MS interactomic procedure, we needed a strep-tagged RnfC version (bait). Therefore, we engineered the shuttle vector pMTL83151*rnfC*-StrepII with a length of 6,063 bp, plus the native *rnf-*promoter (200 bp upstream of CLJU_11360) (**Fig. 1b**), and transferred it into *C. ljungdahlii* wild-type strain. Cultures of *C. ljungdahlii* pMTL83151*rnfC*-StrepII and the wild-type with the empty pMTL vector were grown in the absence and presence of nitrate and underwent the AP-MS/MS interactomic *plus* proteomic procedure. We utilized LC-MS/MS measurements to identify proteins in samples from: **(1)** the elution fraction after protein purification of the wild-type strain (empty vector) as a control for interactomics; **(2)** the elution fraction after protein purification of the strep-tag modified strain for interactomics; and **(3)** the cell-free lysate of the wild-type strain for proteomics (1-3 in **Fig. 1c**). To simplify **Fig. 1c**, we transmitted from these three conditions the samples from the absence and presence of nitrate and also from the cytosolic and membrane fractions to the LC-MS/MS. Thus, we utilized 12 different sample conditions for omic analysis.

In total, 1,248 proteins from the interactomics and 1,549 proteins from the proteomics were detected. Proteins with a unique peptide value of ≥ 2 and presence in a minimum of two biological replicates underwent further descriptive (interactomics) and inferential (proteomics) analysis. The identification of the strep-tagged purified RnfC bait protein in the cytosolic and membrane elution fraction was additionally observed by Western blot analysis. After the SDS-PAGE showed several bands in the concentrated elution fraction, we detected the strep-tagged bait protein on the Western blot membrane for the modified strain with a mass of approximately 55 kDa, which is a close match to CLJU_11360 that was annotated with 49,459 kDa in UniProt (D8GR66) (**Fig. 1d**).

### The Rnf complex in *C. ljungdahlii* is assembled in a flexible protein supercomplex with a strong interaction with energy generation proteins

For the RnfC interactome, we employed q-AP-MS^30,31^ and descriptive statistical analysis of the most prominent interaction partners in the cytosol and membrane following protein purification. We observed a high label-free quantification (LFQ) intensity for the interaction partners that were present in the modified strain, but an almost zero LFQ intensity in the wild-type control. This identified strong bait-prey interactions for the RnfC-interactome both in the absence and presence of nitrate. We utilized the primary advantage of q-AP-MS^28^, which focuses on the dynamics of several protein assemblies, rather than just a one-to-one protein interaction.

For that quantitative approach, the heterotrophic RnfC interactome in the absence of nitrate provided insights into a strong interaction of RnfC with: **(1)** aldehyde alcohol dehydrogenase (AdhE1; CLJU_c16510), **(2)** hydroxylamine reductase (Hcp; CLJU_c27260), **(3)** ethanol dehydrogenase (CLJU_c11880), and **(4)** pyruvate formate lyase subunit B (PflB1; CLJU_c11830). Each of aforementioned four interaction partners had a higher LFQ intensity in the cytosol than in the membrane (**Fig. 2a**). Notably, in the presence of nitrate, the composition of the interaction partners changed. Two of these four identified interaction partners (*i.e.*, AdhE1 and Hcp) were now also detected in the wild-type control and were, therefore, no longer considered in these interaction partner criteria. However, we detected new interaction partners in the presence of nitrate, such as: **(i)** pyruvate formate lyase activating enzyme (PflA1; CLJU_c11840); **(ii)** acetaldehyde dehydrogenase (CLJU_c11960); and **(iii)** ethanolamine utilization protein (CLJU_c11870), totaling 5 interaction partners in the presence of nitrate. Ethanol dehydrogenase and PflB1 were interaction partners in the absence and presence of nitrate (**Fig. 2b**). However, we observed a different behavior for these two interaction partners because in the presence of nitrate the abundance of PflB1 in the membrane fraction became more pronounced than in the cytosol fraction, while this remained similar for ethanol dehydrogenase. PflB1 showed a ∼26-fold higher LFQ intensity for the membrane fraction and only a ∼3-fold higher LFQ intensity for the cytosol fraction in the absence and presence of nitrate, respectively (**Fig. 2b**). With the Rnf complex being located at the membrane, this increase in the membrane fraction in the presence of nitrate identifies the soluble and cytosolic protein PflB1 as a part of the Rnf supercomplex, which may clarify the possible link between proton pumping (Rnf) and energy generation (PflB1).

**Fig. 2.**
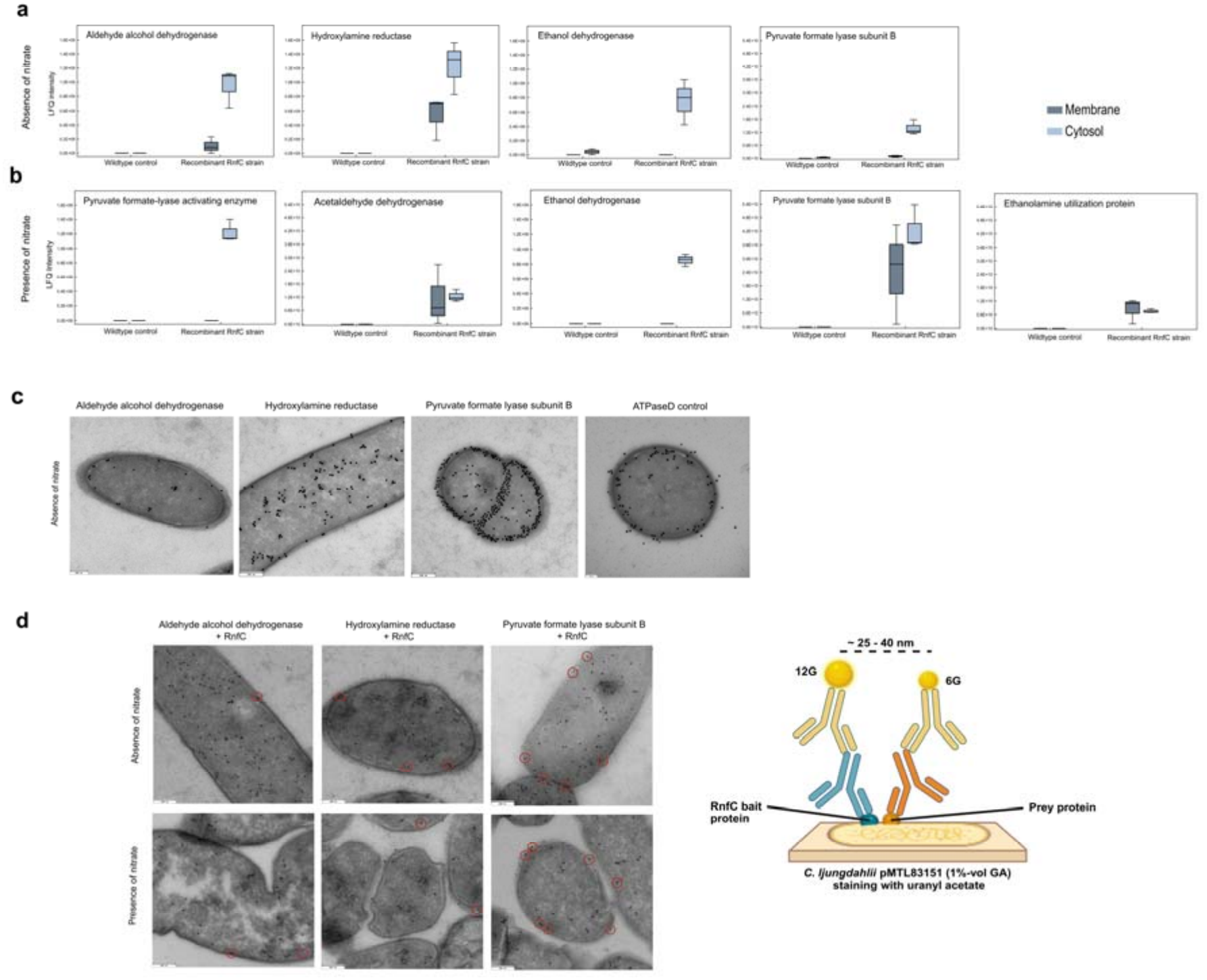
The strong interaction partner of the bait protein RnfC. **a**, Interaction partners of the RnfC bait protein (in the modified recombinant RnfC strain) in the absence of nitrate from the interactomic approach q-AP-MS/MS in the membrane and cytosol in a box-and-whisker diagram. In comparison to the wild-type control, aldehyde alcohol dehydrogenase (AdhE1), hydroxylamine reductase (Hcp), ethanol dehydrogenase, and pyruvate formate lyase subunit B (PflB1) were co-purified and captured with an extraordinarily high LFQ intensity by LC-MS/MS, especially in the cytosol. **b,** In the presence of nitrate, the composition of interaction partners shifted, and with the approach outlined above, we identified the pyruvate formate lyase activating enzyme (PflA1), acetaldehyde dehydrogenase, ethanol dehydrogenase, pyruvate formate lyase subunit B (PflB1), and ethanolamine utilization protein as prey *via* LC-MS/MS. **c,** TEM images of on-section immunogold-labelling of *C. ljungdahlii* pMTL83151 cells with organic carbon and in the absence of nitrate. For labelling primary antibodies against the target protein indicated above the image and secondary antibodies coupled to 6 nm gold were used. The signal was further increased by silver enhancement. Bars = 200 nm (AdhE1, Hcp, PflB1) and 100 nm (ATPaseD control). **d,** Co-localization of RnfC with interaction partners (AdhE1, Hcp, PflB1) as indicated above the images of *C. ljungdahlii* pMTL83151 with organic carbon and in the absence and presence of nitrate by on-section double-labelling. Secondary antibodies were either coupled to 12 nm gold to detect RnfC or to 6 nm gold for AdhE1, Hcp, and PflB1. Red circles show the presence of both 6 nm and 12 nm gold markers in close proximity indicating an interaction of RnfC with the other protein. Bars = 200 nm. Data in panels **a** and **b** underwent descriptive statistical analysis (box-and-whisker diagram) using Python (version 3.12.6 and 3.13), which included computing packages/libraries (*n* = 3 individual biological replicates). Model in **d** was created with BioRender.

However, we wanted to confirm this result with immunogold-labelling experiments to localize the proteins in the cell. We applied on-section immunogold-labelling for three identified interaction partners (AdhE1, Hcp, and PflB1), and included a control that is known to be a membrane-based protein (ATPase synthase D [ATPaseD]) (**Fig. 2c**). Previously, we would have anticipated AdhE1, Hcp, and PflB1 to be cytosolic, while ATPaseD to be part of the membrane. All three interaction partners exhibited a gold-labeling signal at the membrane. PflB1 was primarily located at the membrane, similarly to the membrane-based control whereas AdhE1 and Hcp were also found in the cytosol (**Fig. 2c**). The strong interaction between the Rnf supercomplex and PflB1 (from interactomics) indicated that PflB1 is a component of a supercomplex at the membrane. To provide further evidence, we performed double-labeling experiments using each of the three interaction partners in combination with RnfC. Indeed, we showed a stronger co-localization of RnfC and PflB1 compared to the interaction partners AdhE1 and Hcp for both nitrate conditions (**Fig. 2d**).

### Nitrate triggers a reorganization of the Rnf supercomplex

RnfC interactome analysis indicated the formation of a protein supercomplex that linked RnfC to the energy-conservation and nitrate-assimilation machineries of *C. ljungdahlii*. The presence of nitrate remodels the supercomplex, most notably by increasing RnfC-PflB1 interactions (**Fig. 3a**). The function of Pfl is to catalyze the conversion of pyruvate to formate and acetyl-CoA. With the observed significantly higher PflB LFQ intensity in the presence of nitrate, even with the unchanged overall abundance of PflB1 (proteomics: 0.2 log2FC), we hypothesized that formate production should be higher. To test this, we measured both the growth of *C. ljungdahlii*, which utilizes formate for anabolism, and the absolute formate concentration in the absence and presence of nitrate for heterotrophic conditions. The growth curve was similar in the absence and presence of nitrate, except for the mid-to-late exponential phase for which we achieved a higher maximum cell density of 1.7 ± 0.07 *vs*. 1.2 ± 0.04 OD_600 nm_ after 32 h in the presence of nitrate. Both cultures entered the stationary phase after 40 h at comparable cell densities (**Fig. 3b**). In the presence of nitrate, the growth benefit was correlated with a slight increase in extracellular formate concentration, reaching a maximum of 7.8 ± 0.3 mmol at 40 h (**Fig. 3c**).

**Fig. 3.**
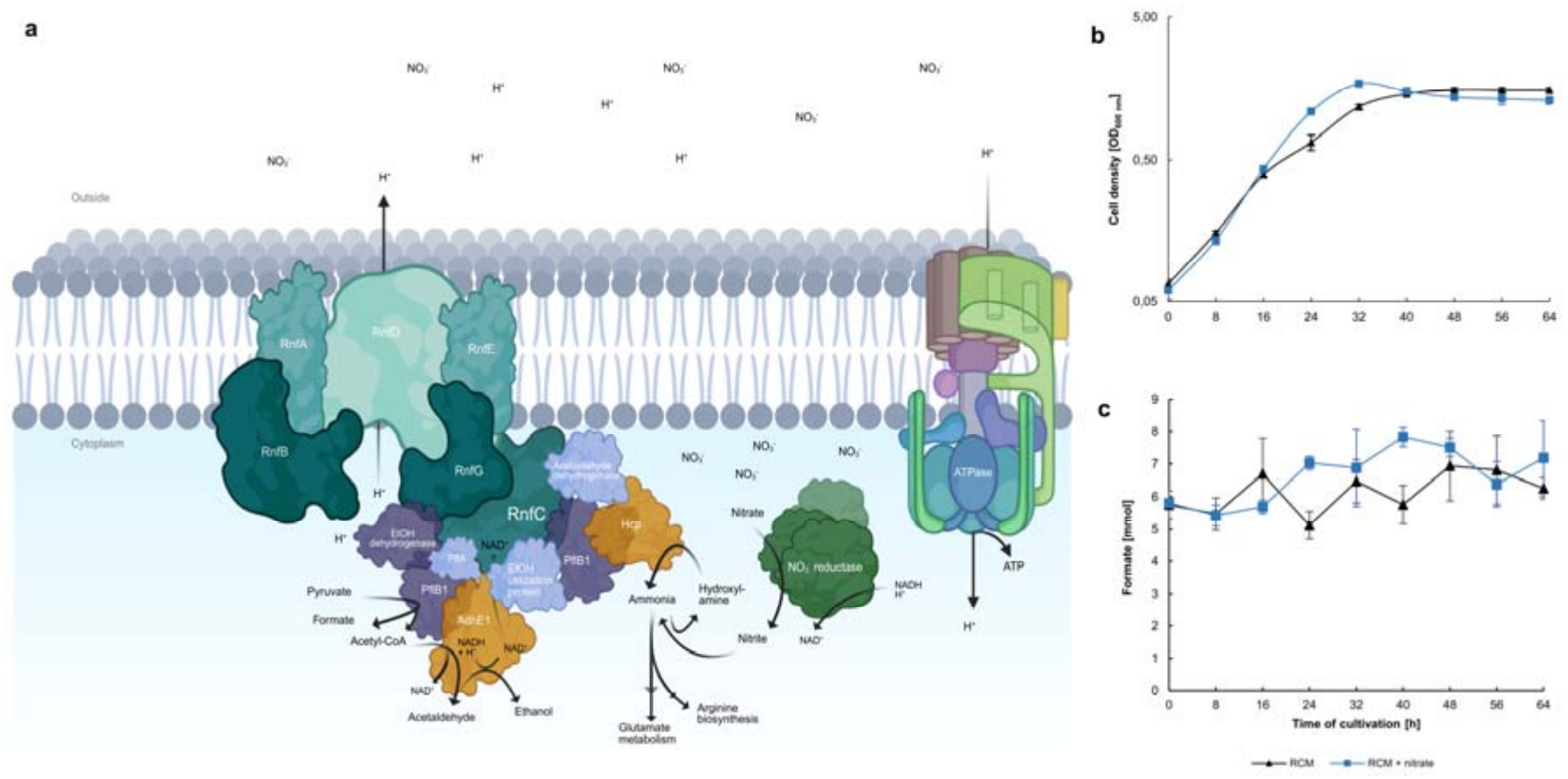
The Rnf supercomplex rearrangement in the presence of nitrate. **a**, The model of the proton translocating and membrane-based Rnf protein supercomplex, the chemiosmotic ATP production *via* ATP synthase, and the nitrate assimilation. Here, we presented the NAD^+^-reducing RnfC subunit and its strongest interaction partners identified by q-AP-MS under heterotrophic conditions. AdhE1 and Hcp (highlighted in yellow) appeared only in the absence of nitrate, whereas PflB1 and ethanol dehydrogenase (highlighted in purple) associated with RnfC regardless of nitrate availability. The addition of nitrate markedly changed the arrangement of the RnfC interactome. Here, we detected proteins, including PflA1, acetaldehyde dehydrogenase, and ethanolamine utilization protein (highlighted in light purple). The consumption of organic carbon *via* the key intermediate acetyl-CoA, and the production of ethanol under NADH-consuming reaction, and NAD^+^ transfer to the Rnf were coordinated through the interplay of PflB, AdhE, and RnfC, conferring an advantage in substrate and electron channeling. In the absence of nitrate, the interaction of Hcp links nitrate assimilation directly to the Rnf complex. Nitrate as an additional electron acceptor led to a rearrangement of the supercomplex with a pronounced increase in the RnfC-PflB1 interaction. **b**, Growth behavior of 64-h-cultivated *C. ljungdahlii* pMTL83151 cells in the presence of organic carbon, 37°C anaerobic environment, and in comparison, between the absence (black line) and presence (blue line) of nitrate. The culture of *n* = 3 biological individual replicates was measured every 8 h at an optical density of 600 nm [OD_600 nm_], and the data were plotted on a logarithmic scale (base 10). In the mid-to-late exponential phase (16-40 h cultivation time), the presence of nitrate conferred a modest growth benefit, yielding a slightly higher maximal OD_600 nm_. **c**, Extracellular formate concentration (mmol) was determined from bacterial culture supernatants of *n* = 3 biological replicates and normalized to an OD_600 nm_ of 5 at each sampling point in 64 h cultivation time. In the presence of nitrate (blue line), formate accumulation and secretion were noticeably higher between 16 h and 48 h of bacterial growth. Formate was only observed in the extracellular samples, and intracellular pools remained below the detection limit. The interactome model in **a** was created with BioRender based on the interactomic data and KEGG database entries. Data in panels **b** and **c** are presented as mean ± SD.

### Nitrate significantly inhibits the Wood-Ljungdahl Pathway in *C. ljungdahlii* in a heterotrophic environment

After identifying the reassembled Rnf supercomplex in the presence of nitrate, we focused on the central energy metabolism in *C. ljungdahlii.* Next, we were interested in the influence of nitrate on cell adaptation, specifically regarding the overall protein content, after cells were grown with organic carbon and in the presence of nitrate. Therefore, we performed a proteomic experiment and identified 1,549 proteins in a minimum of two biological replicates in the cytosolic and membrane fractions after cultivating *C. ljungdahlii* pMTL83151 in the absence and presence of nitrate. According to the cut-off criteria, we went further to an inferential statistical analysis by using the Student’s t-test of the two groups of *C. ljungdahlii* pMTL83151 cells in the absence and presence of nitrate, separately for the proteome in the cytosol and in the membrane. Log2 fold change (log2FC) values of the proteins were calculated and displayed together with their *p*-values (*p* ≤ 0.05) on a negative logarithmic scale to the base 10 (threshold log2FC ≥ |1.0|). Significant changes in the cytosolic and membrane proteome were presented in the volcano plots (**Fig. 4a; blue dots**). Of these, we narrowed down to the 15 proteins that were: **(1)** significantly highest in abundance; and **(2)** significantly lowest in abundance for both the cytosolic and membrane proteome (47 individual proteins in total due to the presence of double hits), and included their metabolic pathways in a heatmap (**Fig. 4b**).

**Fig. 4.**
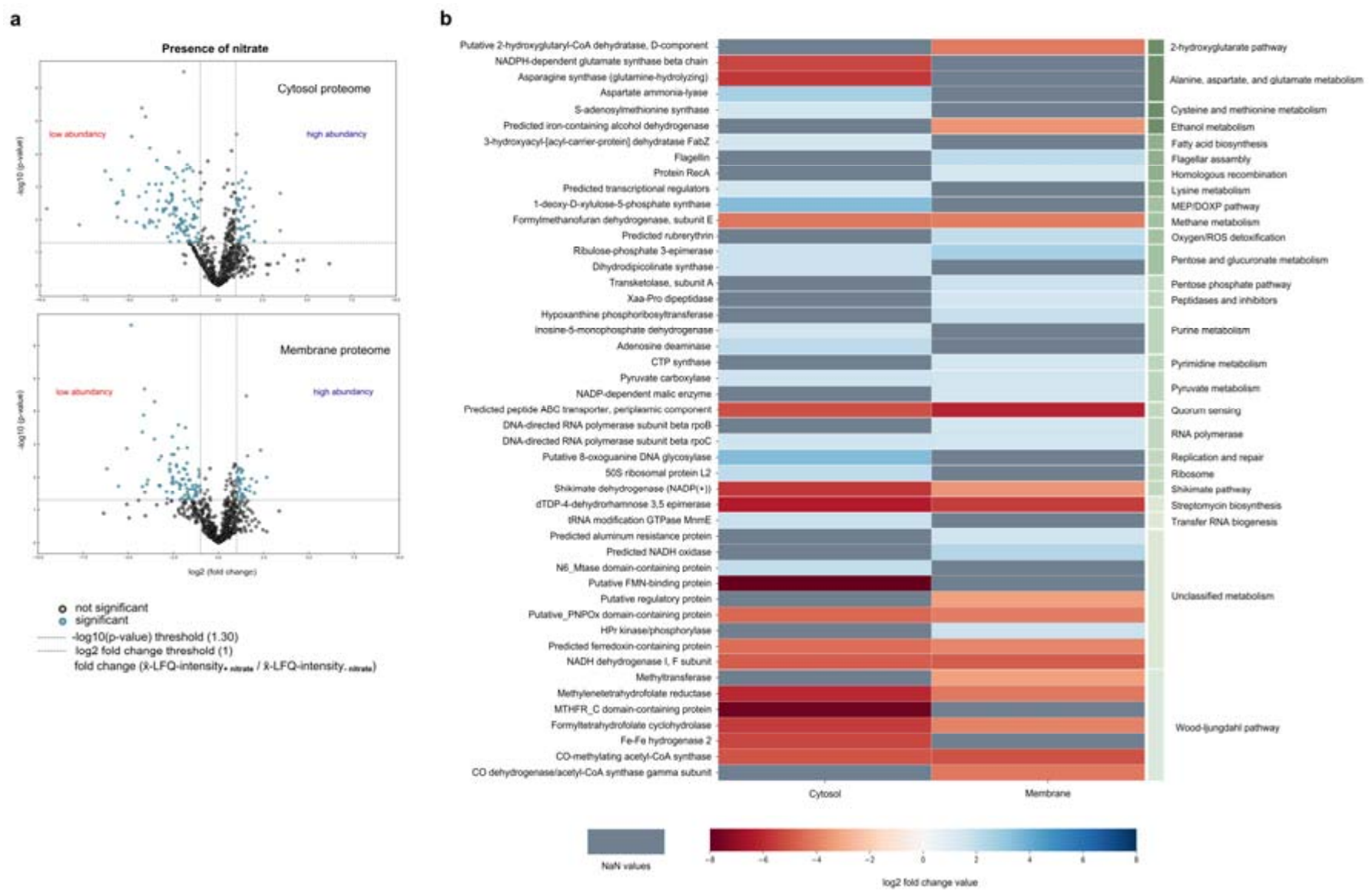
Proteome analysis for *C. ljungdahlii* in the presence of nitrate and organic carbon sources. **a**, Highly significant proteomic changes (blue dots) in the membrane and cytosolic fraction of *C. ljungdahlii* pMTL83151 in the presence of nitrate were presented as log2 fold changes (log2FC) in the LFQ intensity. Proteins were quantified in a minimum of two biological replicates (*n* = 3 individual biological replicates) with a cut-off criterion of ≥ 2 unique peptides. Here, the statistical significance in the proteome analysis between the groups of harvested bacterial cells in the absence and presence of nitrate was calculated using the Student’s t-test and displayed in a volcano plot with *p*-values on a negative logarithmic scale (base 10) and log2FC values. Non-statistically significant proteins (grey dots) were narrowed down by a threshold of *p* ≤ 0.05 and log2FC ≥ |1.0| (horizontal and vertical dashed lines). **b**, The heatmap included the 15 significantly highest and lowest abundant proteins in the cytosol and membrane proteome of *C. ljungdahlii* in the presence of nitrate, which emerged from the proteome analysis according to the Student’s t-test (p < 0.05) (60 proteins in total). Proteins under this criterion were identified in the cytosol and/or in the membrane under the same conditions; otherwise, they were represented as Not-a-Number (NaN) (dark grey box). 47 individual proteins were identified as the highest and lowest significant proteins, while 13 significant proteins were detected in both the cytosol and membrane proteome. The log2FC values were plotted for each protein from a low abundance (red box) to a high abundance (blue box). Proteins were clustered by metabolic pathways (green box) according to the KEGG database. Data in panel **a** went through an inferential statistical analysis, and panels **a** and **b** were conducted using Python (version 3.12.6 and 3.13), including computing packages/libraries. Panel **b** was adjusted with Adobe Illustrator.

In the presence of nitrate, we observed many low-abundant proteins for pathways in central metabolism and secondary pathways (red color in **Fig. 4b**). To expand the picture of protein changes from proteomics, we focused next on changes in the central metabolism for *C. ljungdahlii*, specifically regarding organic carbon feeding. According to the analyzed pathways: **(1)** Glycolysis; **(2)** TCA cycle; **(3)** WLP; **(4)** ethanol/acetate production; and **(5)** nitrogen metabolism, the strongest effect of nitrate supplementation was shown by a highly significant low enzyme abundance in the WLP (**Fig.5**).

**Fig. 5.**
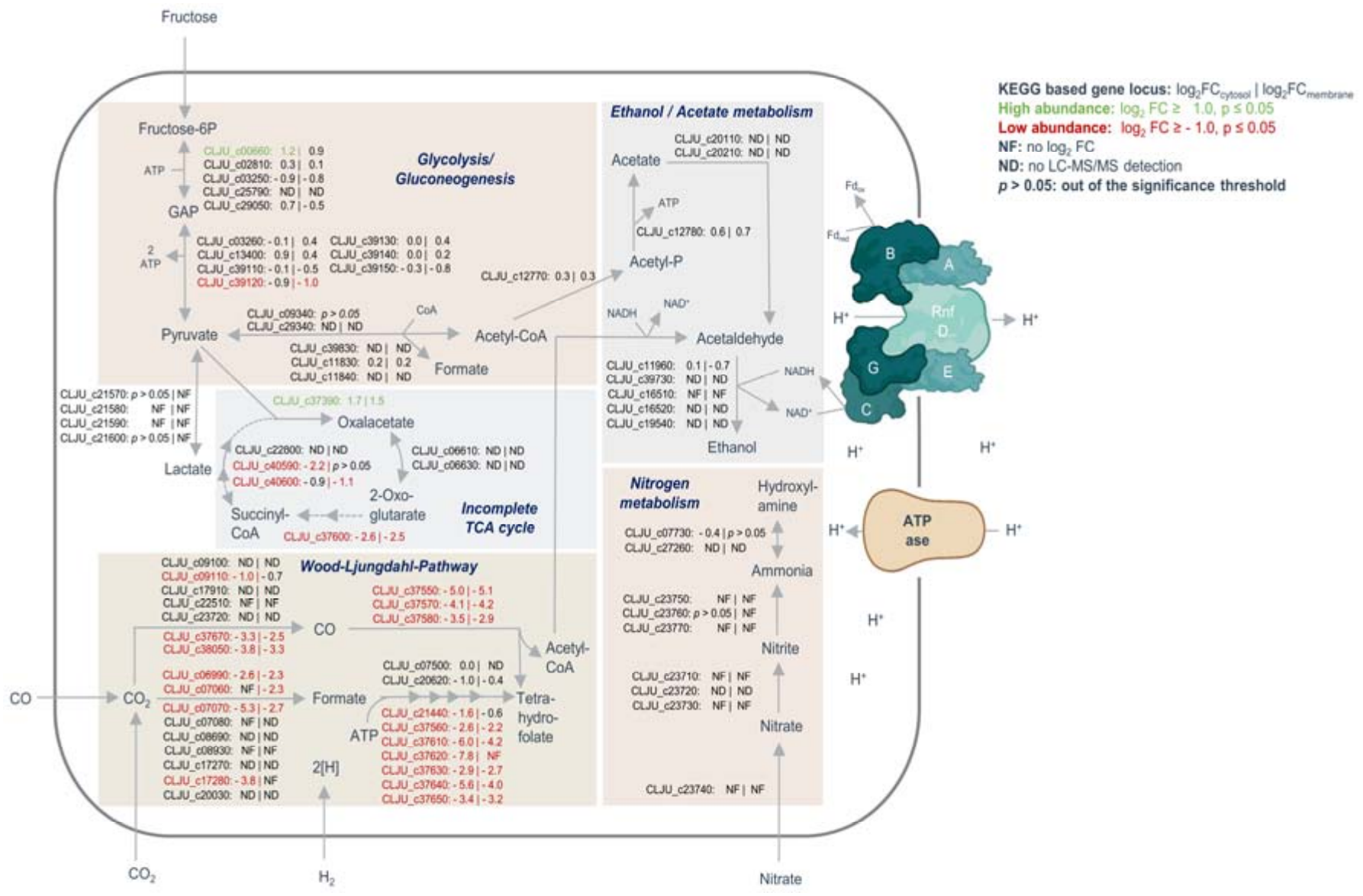
Protein changes of the central energy metabolism for *C. ljungdahlii* in the presence of nitrate. Metabolic model of the protein abundance in the central energy metabolism of *C. ljungdahlii* pMTL83151 in the presence of nitrate. Based on the proteomics, values were presented as log2 fold changes in the cytosolic and membrane fractions regarding the gene locus and metabolic pathway according to the KEGG database. Threshold settings of *p* ≤ 0.05 and log2FC ≥ |1.0| were considered in the proteomic samples in a minimum of two biological replicates (*n* = 3 individual biological replicates) with a cut-off criterion of ≥ 2 unique peptides detected *via* LC-MS/MS. Significantly high and low protein abundance were indicated in green and red, respectively. Narrowed down by that threshold criteria, proteins without changing the abundance are demonstrated in black. Proteins with only LFQ intensity in one condition and therefore a non-calculated log2 fold change are presented as **NF**. Non-LC-MS/MS-detected proteins in the cytosolic and/or membrane fraction are shown as **ND**.

### Nitrate stress leads to major modifications of bacterial cells

In contrast to the nitrate-triggered metabolic insights of the clostridial cell, morphological adaptations were also observed during heterotrophic conditions using scanning electron microscopy (**Fig. 6a**). We sampled *C. ljungdahlii* pMTL83151 cells in the late exponential phase from both heterotrophic and autotrophic growth in the absence and presence of nitrate (**Fig. 6a**). Cell division appears to be incomplete, resulting in very long chains of cells, and most cells are lacking flagella. To determine a potential loss of motility in *C. ljungdahlii* under heterotrophic conditions, we performed a stabbing test in 0.175% soft agar in the absence and presence of nitrate. In the absence of nitrate, cells were grown at the inoculation line at the bottom of the vial after 24 h (**Fig. 6b**). Unanticipated to us, in the presence of nitrate, the motility at the bottom of the vial was increased compared to its absence. However, after 48 h, a full dispersion of growth was observed in the absence and presence of nitrate (**Fig. 6b**). The effect of nitrate was less pronounced and opposite under autotrophic conditions. Here, cells showed signs of stress and less flagella in the absence of nitrate (**Fig. 6a**).

**Fig. 6.**
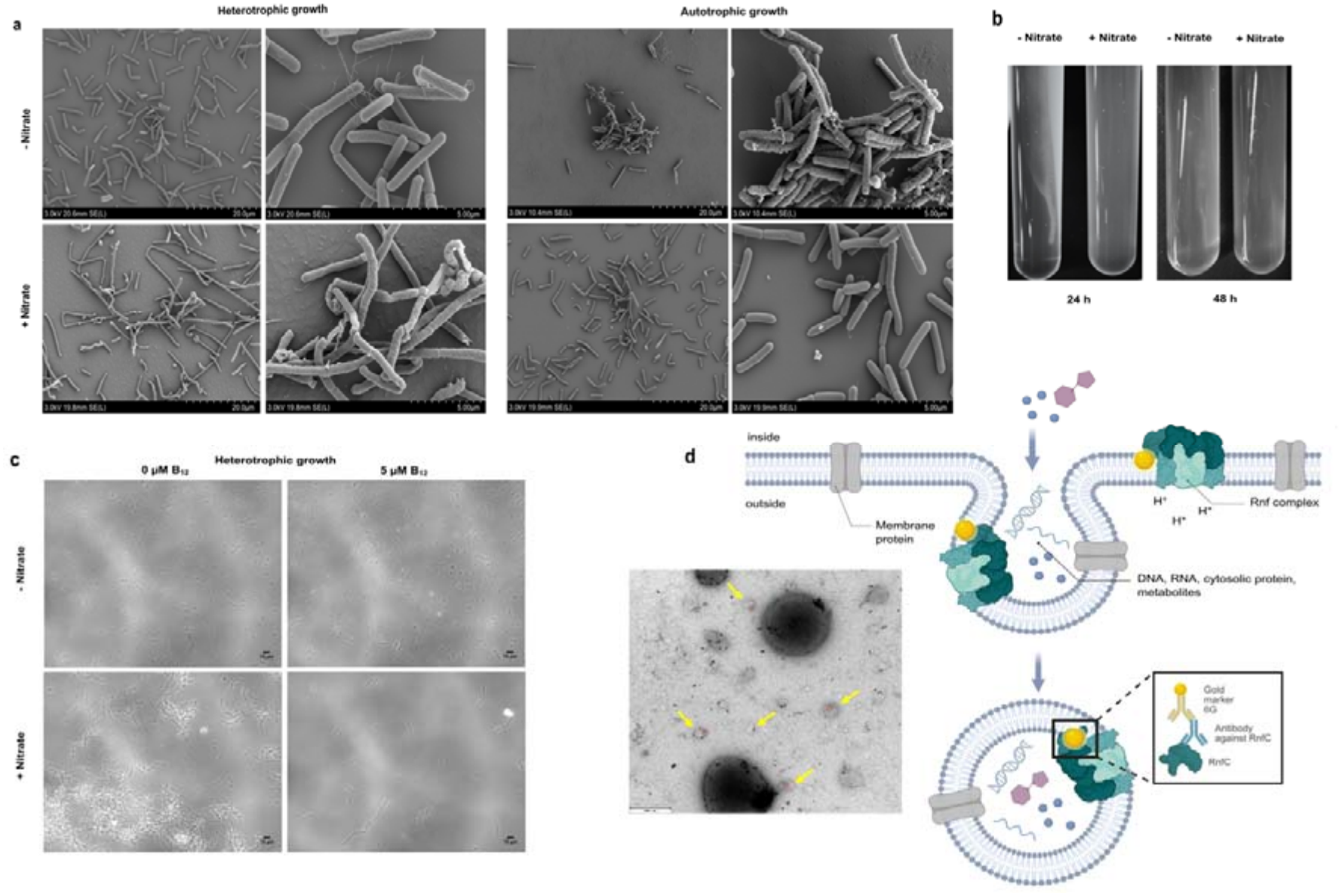
Nitrate leads to a different bacterial cell morphology. **a**, Cell morphology of *C. ljungdahlii* pMTL83151 cells under heterotrophic (in RCM medium) and autotrophic (in PETC medium) cell growth in the absence and presence of nitrate. The anaerobic cultures in the late exponential growth phase were examined using a field-emission scanning electron microscope (scale bars 20 µm or 5 µm in close-up). **b**, Migration of *C. ljungdahlii* pMTL83151 cells from the inoculation line by stabbing into 0.175% soft agar in the absence and presence of nitrate after 24 h and 48 h of cell growth under anaerobic conditions. **c,** light microscope images of heterotrophically grown *C. ljungdahlii* pMTL83151 cells in the late exponential phase in the absence and presence of nitrate and supplemented with 0 and 5 µM vitamin B_12_ were acquired using a total magnification of 400x. **d,** TEM of immunogold-labelling of RnfC (highlighted in red circles) in *C. ljungdahlii* pMTL83151 cells and in the cytoplasmic membrane vesicles (yellow arrows) under heterotrophic conditions and in the absence of nitrate. The primary antibody against RnfC was used in combination with secondary antibody coupled to 6-nm gold. Bar = 500 nm. Illustration of cytoplasmic membrane vesicle biogenesis by blebbing. The model in **d** was created with BioRender.

Thus, nitrate addition under heterotrophic conditions showed effects in stress-induced cell chain elongation and aggregation, which had already been observed with *Pseudomonas aeruginosa*^26,27^. The addition of vitamin B_12_ prevented this phenotype^27^. Light microscope images showed a minor effect by adding 5 µM vitamin B_12_ to *C. ljungdahlii* cultures. Instead of recovering completely to their normal shape, cell aggregates were dissolved, and a few cells recovered to rod-shaped cells (**Fig. 6c**). Besides the morphological modifications, we observed cytoplasmic membrane vesicles^32^ that stained positive for RnfC in immunogold-labelling experiments in cultures in the absence of nitrate, but not in the presence of nitrate (**Fig. 6d**).

## Discussion

Emerson *et. al.* 2019 and Klask *et. al.* 2022 discussed the possible interplay between nitrate supplementation and the Rnf complex, resulting in higher fermentation metabolite and ATP production. Subsequently, our findings reveal the fine-tuned adaptation of the acetogen *C. ljungdahlii,* which was achieved by reordering an Rnf supercomplex to facilitate energy generation in a nitrate-rich and heterotrophic environment. Specifically, by performing an interactomics experiment, we found an interaction between the co-purified NAD^+^ consuming subunit RnfC and proteins involved in energy-generation metabolism (Fig. 1c). With our genetically modified *C. ljungdahlii* pMTL83151*rnfC*-StrepII strain, the non-overexpressed recombinant RnfC (Fig. 1b and 1d) captures notable relevant RnfC-specific interaction partners and illustrates the natural architecture of Rnf-dependent protein interactions at the membrane. Our interactomics identifies an Rnf supercomplex in *C. ljungdahlii* with a flexible architecture that is triggered by environmental changes. Here, RnfC shows an interaction with AdhE1, Hcp, ethanol dehydrogenase, acetaldehyde dehydrogenase, ethanolamine utilization protein, PflA1, and a significantly strong membrane-bound interaction with cytosolic PflB1 in the absence and presence of nitrate (Fig. 2 and 3a). In *E. coli*, PflB interacts with a membrane-located formate transporter^33^ and rapidly produces inner-cell formate as an additional carbon source and acetyl-CoA as a central intermediate of the energy metabolism^34^. Furthermore, the elucidation of the RnfC-PflB interaction in *C. ljungdahlii* underlines the importance of the production of acetyl-CoA, which serves as a substrate for the additional RnfC interaction partner AdhE. During the NADH-dependent conversion of acetyl-CoA to ethanol *via* acetaldehyde, the interaction between AdhE and the NAD^+^-dependent RnfC enables a coupling of NAD^+^/NADH translocation (Fig. 3a) and the increased efficiency in substrate channeling. This mechanism has already been demonstrated to act as a link between the Stickland metabolism and the Rnf complex in *Clostridioides difficile*^35^ or *Clostridium sporogenes*^36^. In a nitrate-rich environment, the Rnf supercomplex in *C. ljungdahlii* obtains a reordered protein-protein interaction architecture, especially with an elevated RnfC-PflB interaction.

A deeper insight into the growth behavior of *C. ljungdahlii* under heterotrophic and nitrate-rich conditions reveals a slightly higher cell density in the exponential growth phase, with the maximum cell density in the stationary phase being the same as in the absence of nitrate. In addition, we elucidate a slightly increased extracellular formate concentration in the presence of nitrate for the mid-to-late exponential phase (Fig. 3b). The higher formate concentration results from the increasing PflB abundance in the RnfC interactome in the presence of nitrate.

Importantly, we have demonstrated this by a significantly unchanged proteome value for PflB (log2FC of 0.2, CLJU_11830 in Fig. 5) under the same experimental setup. Thus, the proteome is equal in the absence and presence of nitrate, but the RnfC-PflB interaction is increased. Moreover, our interactomic results precisely demonstrate the interplay between the Rnf supercomplex and proteins of a bacterial microcompartment, as evidenced by the detected interaction partners AdhE, PflB, PflA, and the ethanolamine utilization protein in *C. ljungdahlii,* in both the presence and absence of nitrate (Fig. 2 and 3a). Bacterial microcompartments harbor utilization proteins for ethanolamine and 1,2-propanediol^37–39^, and show an association with RnfC in *Bilophila wadsworthi*^40^, which strongly supports our findings. The Rnf supercomplex in bacterial microcompartments facilitates the isolation of toxic intermediates, such as acetaldehyde, from the cytosol during energy generation under anaerobic conditions. Besides a possible electron sink^40^, an increased efficiency of the mentioned NAD^+^/NADH recovery system in the bacterial microcompartment through the Rnf supercomplex is very conceivable.

Next, our proteome results present significant changes in the cytosolic and membrane proteome of *C. ljungdahlii* in the presence of nitrate under heterotrophic conditions. A more in-depth examination of the overall proteome in *C. ljungdahlii* reveals more proteins with a lower abundance than *vice versa* (Fig. 4 and 5). Proteins involved in WLP and further central pathways, are present in the overall proteome at very low abundance. Secondary-metabolism pathways and quorum-sensing regulation are known for the direct link to nitrate metabolism in other bacteria^41^, and we demonstrate here a possible repression of proteins in these pathways for *C. ljungdahlii* under heterotrophic conditions. Notably, the increased amount of low-abundant WLP proteins caught our attention and is comparable to the inhibition of the WLP in the presence of nitrate in other anaerobes, such as *Moorella thermoacetica*^20^ and *Clostridium thermoaceticum*^25^, under both heterotrophic and autotrophic conditions. From a thermodynamic viewpoint under autotrophic conditions, the dissimilation of nitrate (ΔG^0,^ = - 600 kJ mol^-1^) in comparison to a CO_2_ reduction (ΔG^0,^ = -95 kJ mol^-1^) shows a higher redox potential and an energetic benefit for the cell^20^, which explains the inhibited WLP. Therefore, we anticipate that in the presence of nitrate under autotrophic conditions, the WLP for *C. ljungdahlii* is inhibited. However, Emerson *et al.* (2019) discussed an uninhibited WLP regulation in the presence of nitrate under autotrophic conditions^22^. We did not perform an overall proteomic experiment under autotrophic conditions. Regardless, we consistently observe proteins for the WLP even in the presence of nitrate under heterotrophic conditions, indicating that the WLP is never off. Hypothetically, the WLP may be regulated by a constitutive molecular regulation system, which is influenced by the presence of nitrate.

Finally, our study reveals cell morphology adaptation in response to the availability of different carbon sources in the presence of nitrate. The presence of nitrate under heterotrophic conditions for *C. ljungdahlii* leads to changes in morphology, such as a lack of flagella, as well as incomplete cell division, resulting in the formation of cell chains. In the presence of nitrate under autotrophic conditions, we observe the prevention of cell-shape disturbances (Fig. 6a), which is the opposite effect of nitrate. Nitrate overcomes a thermodynamic limit of energy availability within the cell, thereby alleviating stress. Stress-induced cell elongation is a phenomenon that has already been described for *Pseudomonas* under anaerobic, heterotrophic conditions in the presence of nitrate^26^. The cell shape returns to normal after vitamin B_12_ supplementation^27^, thereby restoring a balance in vitamin B_12_ concentration to sustain metabolic functionality. For *C. ljungdahlii*, the highest tested non-toxic amount of vitamin B_12_ reveals: **(1)** the prevention of bacterial cell aggregation; and **(2)** some, but not all, cells return to their normal rod-shaped cell form (Fig. 6c). The vitamin B_12_ supplementation for *C. ljungdahlii* shows a similar effect as observed in *Pseudomona*s.

Next, the absence of flagella for *C. ljungdahlii* under heterotrophic conditions in the presence of nitrate does not eliminate motility. We observe a passive sliding motility mechanism for *C. ljungdahlii*, which is a new finding for this microbe. However, this phenomenon has been observed for other Gram-positive bacteria^42^. In addition, during the examination of the cell morphology, we observe, for the first time, the ability to form cytoplasmic membrane vesicles outside of the *C. ljungdahlii* cell. An immunogold-labelling experiment reveals the inclusion of RnfC, which is primarily detected at the vesicle membrane. Therefore, the cytoplasmic membrane vesicles may encompass the full machinery of the previously mentioned Rnf-supercomplex. With interactomics, we also observe a connection of the Rnf supercomplex with bacterial microcompartments. Thus, bacterial microcompartments may be present in the cytoplasmic membrane vesicles. However, this is a hypothesis that would require further investigation. Omic-based studies could provide more insights into the function of these vesicles, which may be of interest in a biotechnological context.

## Methods

### Bacterial strains and growth conditions

*Escherichia coli* TOP10 (Thermo Fisher Scientific, Massachusetts, US, F-*mcrA* Δ(*mrr-hsd*RMS-*mcr*BC) Φ80*Lac*ZΔM15 Δ*Lac*X74 *rec*A1 *ara*Δ139 Δ(*ara-leu*) 7697 *gal*U *gal*K *rps*L (StrR) *end*A1 *nup*G) and *Escherichia coli* ST18 (S17 λpir Δ*hemA*)^43^ strains were grown in adjusted Lysogeny broth (LB) medium^44,45^ (10 g L^-1^ NaCl; 10 g L^-1^ peptone; and 5 g L^-1^ yeast extract). The medium was supplemented by adding 34 µg ml^-1^ chloramphenicol (Cm) and 50 µg ml^-1^ 5-aminolevulinic acid (ALA) as required. Liquid cultures were incubated at 37°C and 150 rpm.

The wild-type *C. ljungdahlii* DSM 13528 (DSMZ, Braunschweig, Germany) and the vector-modified clostridial strains were grown in nitrogen (N_2_) sparged reinforced clostridial medium (RCM)^24^ (5 g L^-1^ fructose; 3 g L^-1^ yeast extract; 10 g L^-1^ meat extract; 10 g L^-1^ peptone; 5 g L^-1^ NaCl; 1 g L^-1^ soluble starch; 3 g L^-1^ sodium acetate; 0.5 g L^-1^ L-cysteine HCl; and 4 mL L^-1^ resazurin solution (0.025 vol-%) and experimental related the medium was supplemented with 5 µg ml^-1^ thiamphenicol and 2 g L^-1^ nitrate for heterotrophic experiments. Furthermore, the clostridial strains were anaerobically grown in PETC media^23,24^ (1 g L^-1^ yeast extract; 0.2 g L^-1^ MgSO_4_ x 7 H_2_O; 1 g L^-1^ NH_4_Cl; 0.1 g L^-1^ KCl; 0.8 g L^-1^ NaCl; 0.1 g L^-1^ KH_2_PO_4_; 0.02 g L^-1^ CaCl_2_ x 2 H_2_O; 10 mL L^-1^ trace element solution (TE, 100x); 10 mL L^-1^ Wolfe’s vitamin solution (100x); 10 mL L^-1^ reducing agent (100x); 4 mL L^-1^ resazurin-solution (0.025 vol-%), fructose was omitted and sparged with a mixture of hydrogen (H_2_) and carbon dioxide (CO_2_) in a ratio of 80/20 vol-% for autotrophic experiments. All clostridial strains were grown under anaerobic conditions at 37°C without shaking. The main anaerobic work was performed in the anaerobic chamber with a 100%-vol N_2_ atmosphere (Glovebox-System UNIlab Pro, MBraun, München, Germany).

### Construction of the strep-tag *rnfC*-bait-vector

The shuttle vector pMTL83151 from the pMTL80000 system^46^, which is suitable for *C. ljungdahlii,* was used as the primary vehicle for all cloning steps to integrate the *rnfC* (CLJU_c11360) recombinantly. We isolated the genomic DNA from a 2 mL *C. ljungdahlii* DSM 13528 exponential culture using a 95°C heat-shock cell disruption for 30 min. The cell lysate was used as a template for PCR amplification (Eppendorf^®^ Mastercycler^®^ Pro S Thermal Cyclers, Eppendorf SE, Hamburg, Germany). The gene of interest, *rnfC* of the predicted electron transport complex of *C. ljungdahlii*, with a length of 1,371 bp (without stop-codon), the 200 bp upstream of *rnfC* (predicted promoter sequence), and a C-terminal Strep-tagII^®^ were amplified and fused with overlapping ends matching to the backbone. For this step, all primers were provided by IDT (Integrated DNA Technologies, Iowa, United States) (**Table S1**), and the Q5^®^ High-Fidelity DNA Polymerase (New England Biolabs, Frankfurt am Main, Germany) was used. Resulting PCR products were purified *via* the QIAquick^®^ PCR Purification Kit (QIAGEN GmbH, Hilden, Germany), and the respective fragment of a C-terminal-strep-tagged-*rnfC* version with 1,628 bp was then cloned into the BamHI-HF^®^/SacI-HF^®^ (New England Biolabs, Frankfurt am Main, Germany) digested pMTL83151 backbone *via* Gibson assembly (NEBuilder^®^ HiFi DNA Assembly, New England Biolabs, Frankfurt am Main, Germany), according to the manufacturer´s protocol. Subsequently, the Gibson assembly mixture harboring the constructed plasmid (referred to below as pMTL83151*rnfC*-StrepII) was transferred into CaCl_2_-competent *E. coli* TOP10 cells (**Table S2**). The isolated plasmid of *E. coli* Top10 pMTL83151*rnfC*-StrepII using the commercially available QIAprep^®^ Spin Miniprep Kit (QIAGEN GmbH, Hilden, Germany) was verified by Sanger sequencing. According to the manufacturer’s protocol, the DNA concentration was determined *via* the Qubit™ Flex fluorometer (Thermo Fisher Scientific, Massachusetts, US).

### Transfer of the pMTL-based-vector in *C. ljungdahlii via* conjugation

A conjugation protocol with an *E. coli* ST18 donor strain with adjustments, which was described elsewhere^24,43,47^, was established to transfer the assembled plasmid pMTL83151*rnfC*-StrepII and the empty vector pMTL83151 in *C. ljungdahlii* DSM 13528. Therefore, the *E. coli* ST18 strain harboring the plasmid of interest was grown overnight in LB medium with the corresponding supplements. Subsequently, 1.5 mL from this grown *E. coli* ST18 pMTL83151*rnfC*-StrepII culture was pelleted and washed twice with 0.5 mL of sterile 1x phosphate-buffered-saline (PBS)-buffer (10 x PBS: 0.137 M NaCl; 0.0027 M KCl; 0.01 M Na_2_HPO_4_; 0.002 M KH_2_PO_4_; pH 7.4). Next, the *E. coli* pellet was transferred into the anaerobic chamber and resuspended in 0.2 mL of the recipient *C. ljungdahlii* cells. The donor-recipient suspension was spotted onto RCM agar plates containing 50 µg ml^-1^ ALA and incubated anaerobically at 37°C for 2-3 days. Visible grown biomass was transferred onto selective RCM plates with 5 µg ml^-1^ thiamphenicol without ALA to avoid *E. coli* ST18 growth and incubated at 37°C for 2-3 days anaerobically. Proper colonies of *C. ljungdahlii* on the selective plates carrying the pMTL83151*rnfC*-StrepII or pMTL83151 were spread again onto fresh selective thiamphenicol plates. This was followed by a verification of the plasmid transfer in *C. ljungdahlii via* an M13 PCR as well as the strain specificity with a *fdhA* PCR (**Table S1**). Constructed strains were identified as *C. ljungdahlii* pMTL83151*rnfC*-StrepII and *C. ljungdahlii* pMTL83151 (**Table S2**).

### Recombinant RnfC production in *C. ljungdahlii* and cell lysate preparation

In general, the *C. ljungdahlii* pMTL83151*rnfC*-StrepII and *C. ljungdahlii* pMTL83151 strains were grown heterotrophically under anaerobic conditions in 50 mL RCM medium with: **(i)** 5 µg ml^-1^ thiamphenicol; and **(ii)** 5 µg ml^-1^ thiamphenicol, 2 g L^-1^ nitrate at an initial optical density (OD_600nm_) of 0.05 at 37°C for 48 h as a pre-culture. Here, we experimentally implemented the wild-type strain harboring the pMTL83151 as a control to identify proteins as contaminants binding to the affinity chromatography material Strep-Tactin^®^ (Strep-Tactin® Superflow® high capacity, IBA Lifesciences GmbH, Göttingen, Germany). The protocol for the bait protein production in *C. ljungdahlii* was established by minor modifications described elsewhere^35^.

2 L of the respective *C. ljungdahlii* main culture was inoculated from the pre-culture with an OD_600nm_ of 0.05 and grown at 37°C until it reached the late exponential phase. After 48 h, the cells of the main culture were harvested at 3,000 x g at 4°C for 20 min (Thermo Scientific™ Sorvall™ LYNX™ 6000, Fisher Scientific GmbH, Schwerte, Germany). The bacterial cell pellet was washed with 20 mL of 1 x PBS buffer and centrifuged at 3,000 x g at 4°C for 15 min (Eppendorf^®^ Centrifuge 5920R, Eppendorf SE, Hamburg, Germany). We used a mechanical cell disruption *via* the FastPrep-24™ 5G (MP Biomedicals Germany GmbH, Germany) for the cell lysis. Therefore, the bacterial cell pellet was resuspended in 10 mL of resuspension buffer (0.1 M Tris-HCl pH 7.5; 0.001 M EDTA; 0.15 M NaCl; 0.005 M dithiothreitol (DTT); 1 protease inhibitor tablet (cOmplete™ Mini, EDTA-free, Protease Inhibitor Cocktail Tablets, Roche Deutschland Holding GmbH, Grenzach-Wyhlen, Germany) and filled into reaction tubes with glass beads (Bigprep, Lysing Matrix B, MP Biomedicals™ Germany GmbH, Eschwege, Germany) in a 1:1 ratio (w/v). The bacterial cell disruption was performed under 6.5 m s^-1^ for 30 s in four cycles, and the cells were stored on ice during a 5 min break between each run. The cell-free extract was centrifuged again at 2,000 x g for 20 min at 4°C, and the resulting supernatant was filled into ultracentrifugation tubes (Polypropylene centrifuge tubes, 14 x 95 mm, Beckman Coulter GmbH, Krefeld, Germany) and followed by a separation step of the membrane and soluble fraction in the cell-free extract by ultracentrifugation at 40,000 rpm for 1 h 15 min at 4°C (Optima XPN-100 Ultracentrifuge, Rotor: SW 40 Ti, Beckman Coulter GmbH, Krefeld, Germany). Both fractions were treated and purified separately, with a focus on identifying membrane and cytosolic proteins, particularly in their interaction with the Rnf complex.

### Establishment of bait-prey complex co-purification *via* affinity chromatography

The capture of proteins in a bait-prey complex from *C. ljungdahlii* pMTL83151*rnfC*-StrepII out of the soluble and the membrane fraction was performed with an affinity chromatography Strep-Tactin^®^ (Strep-Tactin^®^ Superflow^®^ high capacity, IBA Lifesciences GmbH, Göttingen, Germany) purification step according to the manufacturers’ protocol (IBA Lifesciences, Göttingen, Germany) and elsewhere^35^ with minor modifications.

Here, we solubilized proteins from 0.15 g of the cell membrane in 5 mL of the solubilization buffer (0.0188 M K_2_HPO_4_; 0.0012 M KH_2_PO_4_, 1.8 %-vol Triton X-100) for 2 h on ice under gentle rotation, followed by centrifugation at 13,000 rpm for 10 min at room temperature. The resulting protein solution in the supernatant was collected onto a Strep-Tactin^®^ high capacity column with 0.5 mL of Strep-Tactin^®^ material (Strep-Tactin^®^ Superflow^®^ high capacity, IBA Lifesciences GmbH, Göttingen, Germany). The non-binding and unspecific proteins were removed by five washing steps with the W-buffer (0.1 M Tris-HCl; 0.15 M NaCl; 0.001 M EDTA; 0.005 M DTT). Elution of the bait-prey complexes was performed by adding 1.5 mL of E-buffer (0.1 M Tris-HCl; 0.15 M NaCl; 0.001 M EDTA; 0.005 M DTT; 0.0025 M D-desthiobiotin) and an incubation step of 15 min before collecting the elution fraction.

Besides that, the soluble fraction, to capture bait-prey complexes from the cytosol, was mixed with 0.25 mL of the 2 mg ml^-1^ Avidin solution, followed by a 10-min incubation step and transferred onto a Strep-Tactin^®^ high-capacity column with 1 mL of Strep-Tactin^®^ material (Strep-Tactin^®^ Superflow^®^ high capacity, IBA Lifesciences GmbH, Göttingen, Germany). The column was washed, and the proteins were eluted with the buffers mentioned above, but here with 3 mL of E-buffer. The cell-free extract (membrane and cytosolic fraction) was purified from the control strain *C. ljungdahlii* pMTL83151 by the same experimental process.

Every fraction was collected, and samples for: **(i)** SDS-PAGE/Western blot analysis (40 µL); and **(ii)** LC-MS/MS (200 µL) for proteomics (sample before protein purification) and interactomics (sample of the elution fraction) was taken. Additionally, for step (i) the elution fraction was concentrated *via* an Amicon^®^ Ultra -0.5 mL centrifugal filter (Ultracel^®^ -10K, Merck KGaA, Darmstadt, Germany), and a centrifugation step at 2,000 rpm for 2 min performed the elution from the centrifugal concentrator. The protein concentration was determined with the Qubit™ Flex fluorometer according to the manufacturer’s protocol (Thermo Fisher Scientific, Massachusetts, US).

### SDS-PAGE and Western blot analysis of the strep-tagged bait protein

For the SDS-PAGE analysis, 40 µL of the fractions during the preparation of the cell lysate and protein purification were mixed with 15 µL 4xSDS sample buffer (0.1 M Tris-HCl, pH 6.8; 40%-vol glycerol; 0.11 M SDS; 0.002 M ß-mercaptoethanol; 0.003 M bromphenol blue). The samples were incubated at 95°C for 15 min and centrifuged at 13,000 rpm for 2 min. 7 to 10 µL were loaded onto a 15 % SDS-gels and proteins were separated for 45 min at 45 mA per gel. One gel was stained with the InstantBlue^®^ Coomassie Protein Stain solution (Abcam Limited, Cambridge, UK), and the corresponding second gel was used for Western blot analysis. For the blotting experiment, a polyvinylidene difluoride (PVDF) membrane was first activated in methanol and then incubated for 5 min in blotting transfer buffer (0.025 M Tris-HCl, pH 8.5; 0.15 M glycine; 10%-vol methanol).

Meanwhile, the SDS gel and the Whatman™ paper (Whatman™ Gel Blot Paper GB003, GE Healthcare GmbH, Düsseldorf, Germany) were incubated in the same transfer buffer for 5-10 min. The protein transfer onto the membrane was performed in a semi-dry blotting way with the Trans-Blot® Turbo™ Transfer system (Bio-Rad Laboratories GmbH, Feldkirchen, Germany) for 30 min at 10 V. Strep-tagged proteins were detected by a chromogenic detection protocol with alkaline phosphatase (AP) with minor modifications (Strep-tag® detection in Western blots, IBA GmbH, Göttingen, Germany) at room temperature.

Briefly, we blocked the membrane in 20 mL of TBS-blocking buffer (20 mL TBS-buffer (0.05 M Tris-HCl, pH 7.4; 0.14 M NaCl); 3 %-weight/vol BSA; 0.1 %-vol Tween20) for 1 h with gentle shaking. The membrane was washed in 20 mL of TBS-Tween buffer (20 mL TBS-buffer; 0.1 %-vol Tween20) for 5 min. The step was repeated three times under gentle shaking. Next, the membrane was incubated in 10 mL of TBS-Tween buffer mixed with 2.5 µL of the *Strep*-Tactin^®^ alkaline phosphatase (AP) conjugate (1:4000) (IBA Lifesciences GmbH, Göttingen, Germany) for 1 h. Non-binding AP conjugate was washed away with 20 mL of TBS-Tween buffer and TBS-buffer twice for 1 min. The membrane was transferred in 20 mL of reaction buffer (0.1 M Tris-HCl, pH 8.8; 0.1 M NaCl; 0.005 M MgCl_2_; 10 µL 7.5 %-weight/vol nitrotetrazolium blue solution; 60 µL 5 %-weight/vol 5-bromo-4-chloro-3-indolyl phosphate solution) and the chromogenic reaction *via* the AP was performed. The detection was visible directly on the membrane, and once an optimal signal:background ratio was developed, the reaction was quenched with distilled water.

### LC-MS/MS and MS data processing for proteomics and interactomics

For a label-free and gel-based relative quantification of the whole protein content for: **(i)** proteomics; and **(ii)** interactomics, 200 µL of the samples from the respective fraction was taken for the analysis. Here, we analyzed the proteome of *C. ljungdahlii* pMTL83151 and the RnfC interactome after the Strep-Tactin® purification of the cell-free extract from *C. ljungdahlii* pMTL83151*rnfC*-StrepII in comparison to the wild-type control *C. ljungdahlii* pMTL83151. According to the instruction manual, protein samples were loaded on a NuPAGE 12% Bis-Tris gel (Thermo Fisher Scientific, Massachusetts, US). After a short run of 10 min at 200 V, proteins were stained with Ready Blue Protein Gel stain (Merck KGaA, Darmstadt, Germany), and in-gel digested with trypsin as described elsewhere^48^. Extracted peptides were desalted on C18 StageTips^49^ and separated on an EASY-nLC 1200 UHPLC system (Thermo Fisher Scientific, Massachusetts, US) that was on-line connected to a quadrupole Orbitrap Exploris 480 mass spectrometer *via* a nanoelectrospray ion source (all Thermo Fisher Scientific, Massachusetts, US).

Afterwards, 0.5 µg of peptides (based on stained protein intensity) was loaded on an analytical HPLC-column (20cm x 75µm, in-house packed with 1.9 μm ReproSil-Pur C18-AQ silica beads (Dr. Maisch GmbH, Ammerbuch-Entringen, Germany)) at a flow rate of 700 nl min^-1^ of solvent A (0.1% formic acid) and a maximum back-pressure of 850 bars, peptides were eluted using a 46 min segmented gradient of 10-33-50% of HPLC solvent B (80 % acetonitrile in 0.1% formic acid) at a flow rate of 200 nl min^-1^. Peptides were ionized at 2 kV and a temperature of 275°C. Full scans were acquired in a scan range of 300-1650 m/z. MS and MS/MS spectra were collected at resolution 60k and 30k, respectively, with an automatic gain control (AGC) set to standard and a maximum ion injection time set to automatic. Positively charged peptides were analyzed in a data-dependent acquisition mode, in which the isolation window was set to 1.3 m/z. In each scan cycle, the 20 most intense precursor ions were picked up for higher energy collision-induced dissociation (HCD) fragmentation using a normalized collision energy of 28. MS data were processed using default parameters of the MaxQuant software package (v1.6.14.0)^50,51^.

We performed a database search against a target-decoy^52^ database of *C. ljungdahlii* (4,150 entries, downloaded on the 2^nd^ of June 2021) and 286 commonly observed contaminants. Full tryptic specificity was required, and up to two missed cleavages were allowed. Protein N-terminal acetylation and oxidation of methionine were set as variable modifications. Carbamidomethylation of cysteine was defined as fixed modification. For the main search, the mass tolerance was set to 4.5 and 20 parts per million (ppm) for peptides and fragment ions, respectively. Peptide, protein, and modification site identifications were filtered at a false discovery rate (FDR) of 0.01. The Intensity Based Absolute Quantification (iBAQ) and Label-Free Quantification (LFQ) algorithms were enabled, as was the “match between runs” option^53^. The processed table with the LFQ values of the membrane and cytosolic RnfC-interactome of *C. ljungdahlii* pMTL83151*rnfC*-StrepII in comparison to *C. ljungdahlii* pMTL83151, and the proteome of the wild-type in three biological replicates and ≥ 2 unique peptides in the absence and presence of nitrate were used for further analysis steps. Statistical significances in the log2 fold change (log2FC) values in the clostridia cytosolic or membrane proteome between the groups of harvested *C. ljungdahlii* pMTL83151 in the absence and presence of nitrate were calculated using the Student’s t-test presented in a volcano plot and further analyzed in the heatmap plotting. For interactomics, the LFQ values of three biological replicates from the modified clostridia RnfC strain and wild-type control, in the absence and presence of nitrate, the interaction partners were analyzed in a descriptive statistical manner using a box-and-whisker diagram (boxplot). The calculation, analysis, and plots were conducted using Python (3.12.6 and 3.13 version) scripts, including commonly used Python computing packages/libraries such as SciPy, NumPy, Matplotlib, Pandas, and Seaborn.

### Polyclonal antibodies against bait and interaction partners

To localize RnfC (CLJU_c11360), AdhE1 (CLJU_c16510), Hcp (CLJU_c27260), PflB1 (CLJU_c11830), predicted nitrate reductase NADH oxidase (CLJU_c23710), and RnfB (CLJU_c11410) polyclonal antibodies against three synthetic peptides from each protein were raised in rabbits and produced by Davids Biotechnologie GmbH, Regensburg, Germany. The peptides were chosen based on the protein sequence and a prediction of suggested peptides (regarding antigenicity, solubility, and epitope prediction provided by the company).

For on-section immunogold-labelling experiments, we used antibodies against one peptide for each protein of interest: #1 (REN-KSF) against RnfC (CLJU_c11360), #10 (REN-SED) against AdhE1 (CLJU_c16510), #14 (REN-DGR) against Hcp (CLJU_c27260), #18 (REN-AHF) against PflB1 (CLJU_c11830), #21 (REN-KLG) against predicted nitrate reductase NADH oxidase (CLJU_c23710), and #22 (REN-KRF) against RnfB (CLJU_c11410) (**Table S3**). Additionally, we used an antibody against ATP synthase subunit D raised in rabbit as a further membrane control in the immunogold labeling experiment. The serum for this antibody was kindly provided by Prof. V. Müller (University of Frankfurt, Germany).

### On-section immunogold-labelling to localize proteins co-localization by TEM

From a *C. ljungdahlii* pMTL83151 pre-culture, the main culture for heterotrophic growth was inoculated under anaerobic conditions in 25 mL of RCM medium with: **(i)** 5 µg ml^-1^ thiamphenicol; and **(ii)** 5 µg ml^-1^ thiamphenicol, 2 g L^-1^ nitrate at an initial optical density (OD_600nm_) of 0.05 and cultivated at 37°C for 2 days. For autotrophic growth conditions, we used the same strain and supplements in PETC media sparged with a mixture of hydrogen (H_2_) and carbon dioxide (CO_2_) in a ratio of 80/20 vol-%. For TEM, cells were fixed with 4%-vol formaldehyde in 0.1 M phosphate buffer pH 7.4, embedded in gelatine, infiltrated with sucrose, and frozen according to the Tokuyasu method^54^. Thawed cryosections were blocked, incubated with the primary antibody (**Table S3**) for 1-2 h at room temperature or overnight at 4°C, washed, and incubated with the secondary antibody coupled to either 6 nm or 12 nm gold for 1 h at room temperature (goat anti-rabbit IgG-6 nm gold or goat anti-rabbit IgG-12 nm gold, Jackson ImmunoResearch Laboratories Inc., West Grove, USA). In case of 6 nm gold, the signal was increased by silver enhancement (R-Gent, Aurion, Wageningen, Netherlands). After a short fixation (1%-vol glutaraldehyde in phosphate-buffered saline), the sections were stained with uranyl acetate and embedded in methylcellulose/uranyl acetate^55^. Samples were analyzed with a Tecnai Spirit (Thermo Fisher Scientific, Massachusetts, US) operated at 120 kV.

### Visualization of cell morphology by SEM

For scanning electron microscopy (SEM), *C. ljungdahlii* pMTL83151 cells were cultivated in RCM and PETC under the same experimental conditions as mentioned for TEM. Cells were fixed in 2.5%-vol glutaraldehyde/4%-vol formaldehyde in 0.1 M phosphate buffer for 2 h at room temperature and further overnight at 4°C. Cells were mounted on poly-L-lysine-coated coverslips and post-fixed with 1%-vol osmium tetroxide for 45 min on ice. Subsequently, samples were dehydrated in a graded ethanol series followed by critical point drying (CPD300, Leica Microsystems, Wetzlar, Germany) with CO_2_. Finally, the cells were sputter-coated with a 5 nm thick layer of platinum (CCU-010, Safematic, Zizers, Switzerland) and examined with a field emission scanning electron microscope (Regulus 8230, Hitachi High Technologies, Tokyo, Japan) at an accelerating voltage of 3 kV.

### Clostridial growth behavior and HPLC-based analysis of formate production

We tested the intracellular and extracellular formate content from *C. ljungdahlii* pMTL83151 in the presence and absence of nitrate under heterotrophic conditions *via* a high-pressure liquid chromatography (HPLC) based system. Therefore, a pre-culture of the bacteria cells was prepared in 50 mL of RCM medium with: **(i)** 5 µg ml^-1^ thiamphenicol; and **(ii)** 5 µg ml^-1^ thiamphenicol, 2 g L^-1^ nitrate at an OD_600nm_ of 0.05 at 37°C and incubated for 24 h in the anaerobic chamber. Next, the main culture was prepared in 400 mL of RCM medium with the respective supplements and incubated at 37°C under anaerobic conditions. During the 64-h bacterial cell growth, we sampled every 8 h for: **(1)** cell density measurement; and **(2)** HPLC sampling (intracellular and extracellular cell-free fraction). The sample volume of the cells for the HPLC measurement was normalized to an OD_600nm_ of 5 at every time point of the bacterial cell growth status. The cells were centrifuged for 15 min at 4°C and 3,700 x g, and 2 mL of the cell-free supernatant was used to analyze extracellular formate content. The corresponding cell pellet was mechanically disrupted *via* the FastPrep®-24 (6.5 m s^-1^ for 30 s in four cycles). Therefore, the cell pellet was washed in 0.5 mL of 1xPBS solution, centrifuged again at 13,500 rpm for 10 min, and resuspended in 800 µL of resuspension buffer (0.1 M Tris-HCl pH 7.5; 0.001 M EDTA; 0.15 M NaCl; 0.005 M dithiothreitol (DTT)). The cell solution was filled into reaction tubes with glass beads (1:1 ratio (w/v)) and followed by the mechanical cell disruption step. Cell debris were removed by centrifugation at 13,500 rpm for 10 min, and we used the supernatant to measure the intracellular formate content. Next, 500 µL of each cell-free fraction (intra- and extracellular sample) was filtered into HPLC/GC vials (VWR, Germany).

Formate concentration in the extracellular and intracellular cell-free samples from *C. ljungdahlii* pMTL83151 and an external standard of 0.0005 M to 1 M sodium formate were analyzed with the HPLC (LC20, Shimadzu, Japan) *via* an Aminex HPX-87H column. Formate was eluate with 0.005 M sulfuric acid solution. Here, the method is based on a flow rate of 0.6 mL min^−1^ (LC-20AD), 65°C oven temperature, and 30 min. The injection volume of each sample was 20 µL and taken *via* the autosampler unit (SIL-20ACHT). All HPLC samples were randomized and measured using the Realtime Analysis program (LC20, Shimadzu, Japan). After the run, the formate standard was analyzed with the program lab solution (LC20, Shimadzu, Japan), and the calibration curve with the respective area [%] and concentration [mM] at a retention time of 14.1 min was calculated. Next, we analyzed the extracellular and intracellular cell-free samples from *C. ljungdahlii* pMTL83151 by using the same program regarding the standard calibration curve. The formate concentration was quantitatively calculated with the HPLC. Calculating extracellular and intracellular formate from *C. ljungdahlii* pMTL83151 in the absence and presence of nitrate was performed with three biological replicates.

## Motility test

A motility phenotype by potentially disrupted flagella of *C. ljungdahlii* in the absence and presence of nitrate was tested, and an adapted version of a protocol that was previously described^56,57^ was performed. Briefly, *C*. *ljungdahlii* pMTL83151 was cultivated onto RCM agar plates with 5 µg ml^-1^ thiamphenicol first. Grown biomass was spread onto RCM plates with 5 µg ml^-1^ thiamphenicol, and additionally, plates were supplemented with 2 g L^-1^ nitrate. After 35 h - 40 h, the grown clostridial cells from different conditions were transferred by stabbing in 0.175% RCM agar with the corresponding supplements and incubated for 24 h - 48 h under anaerobic conditions at 37°C in the anaerobic chamber. After the cultivation time, cell growth was observed in the stabbing line or the entire tube.

## Vitamin B_12_ feeding

Nitrate-induced stress leading to a cell elongation phenotype has already been reported in Pseudomonas^27^, where supplementation with vitamin B_12_ (cobalamin) recovered the normal cell morphology. Based on these results, we tested the effect of vitamin B_12_ in *C. ljungdahlii* grown in the presence and absence of nitrate. Main cultures were inoculated from *C. ljungdahlii* pMTL83151 precultures grown in 50 mL RCM medium containing: **(i)** 5 µg ml^-1^ thiamphenicol; and **(ii)** 5 µg ml^-1^ thiamphenicol, 2 g L^-1^ nitrate. Using the same media conditions for the main culture, we additionally added 0, 0.5, 1.0, 2.5, and 5.0 µM vitamin B_12_ solution (1 mM stock). Bacterial cells were incubated for 3 days at 37°C under anaerobic conditions, and morphology was analyzed by light microscopy Olympus BX41TF with the monochrome camera system BFS-U3-32S4M-C (Olympus Corporation, Tokyo, Japan).

## Data availability

Data information supporting the findings of this study are available in the article, code availability, and supplementary information. Source data are directly provided with this study. The mass spectrometry proteomics data have been deposited to the ProteomeXchange Consortium via the PRIDE^58^ partner repository with the dataset identifier PXD077582. Further information about other data supporting the findings of this study can be requested from the corresponding author with a relevant research interest.

## Code availability

Computer codes for the analyses are available at Zenodo (https://doi.org/10.5281/zenodo.20835996)^59^.

## Acknowledgements

This work was funded by the Novo Nordisk Foundation CO_2_ Research Center (CORC) (NNF21SA0072700) and BMFTR (ThermoSynCon, grant number 031B0857D). We thank the members of ThermoSynCon and CORC consortium for their professional discussions and support. We are grateful to Volker Müller (University of Frankfurt, Germany) for the helpful discussions, for support, and for providing the ATPase antibody material as a control for immunogold labelling. We acknowledge Nicolai Kreitli (University of Tübingen, Germany) for the technical assistance with the HPLC measurements. We thank Marios Tzialidis (Reutlingen University, Germany) for the introduction and IT support in Python and the associated programs. We thank Davids Biotechnologie GmbH (Regensburg, Germany) for producing the polyclonal antibodies used in the immunogold labelling experiment. We thank Irina Droste-Borel and Anke Biedermann from the Proteome Center Tübingen for their technical support in sample preparation for mass spectrometry. We thank the Proteome Center Tübingen (Tübingen, Germany) and the Electron Microscopy Facility at the Max Planck Institute (Tübingen, Germany) for their collaboration.

## Author information

### Contributions

K.E.R., C.M.K., B.M., and L.T.A. initiated and designed the study. K.E.R. performed and analyzed the growth experiment, construction of the bait-vector, conjugation experiments, protein production for proteomics and interactomics, protein co-purification for interactomics, SDS-PAGE, Western blot analysis, formate concentration measurement, vitamin B_12_ test, and motility test. LC-MS/MS measurements and MS data processing for the interactomic and proteomic experiments were performed by M.F.W. in a collaboration with M.F.W. and B.M. Python based studies and plots for the Omic-experiments were performed by K.E.R. For electron microscopy, samples were prepared and analyzed by B.S., I.K., and K.H.. L.T.A. supervised the project. K.E.R. and L.T.A. wrote the manuscript, while all authors commented on the paper and approved the final version.

### Ethics declarations

We declare no conflict of interest.

### Ethics and consent to participate declarations

Not applicable

