## Supplementary Tables for "Nitrate availability mediates protein interactions at the Rnf complex and energy metabolism in *Clostridium ljungdahlii*"

Supplemental table 1: List of the primers used in this study

| No.: | Primer name: | Sequence 5` to 3`: | Note: | Reference: |
|---|---|---|---|---|
| 1 | pRnfC_fw | AAACTTTAATTAATGGAGAGACTTTTAAAACT | Amplification: *rnfC* (1371 bp without stop codon) + 200 bp upstream (predicted promotor) of the wild-type *C. ljungdahlii* DSM 13528 | IDT |
| 2 | RnfC_without stop_rev | TTTTAAGACCTCTTCTTTTTCTTTCTTTTC | Amplification: *rnfC* (1371 bp without stop codon) + 200 bp upstream (predicted promotor) of the wild-type *C. ljungdahlii* DSM 13528 | IDT |
| 3 | NEB_pRnfC_fw | TTACGAATTCGAGCTAAACTTTAATTAATGGAGAGAC | Amplification: *rnfC*_ predicted promotor sequence (1571 bp) and fused a C-terminal Strep-tagII® (24 bp + 3 bp stop codon) and 15 bp overlapping ends to pMTL83151 plasmid (N-terminal) | IDT |
| 4 | RnfC_strep-tagII | TCACTTTTCAAATTGTGGGTGGCTCCATTTTAAGACCTCTTCTT | Amplification: *rnfC*_ predicted promotor sequence (1571 bp) and fused a C-terminal Strep-tagII® (24 bp + 3 bp stop codon) and 15 bp overlapping end to pMTL83151 plasmid (N-terminal) | IDT |
| 5 | NEB_RnfC_strep-tagII_rev | CGACTCTAGAGGATCTCACTTTTCAAATTGTGG | Amplification: *rnfC*_ predicted promotor sequence_strep-tagII®_N-terminal overlapping end (1613 bp) and 15 bp C-terminal overlapping end to pMTL83151 plasmid; PCR together with primer #3 ; final product: 1628 bp | IDT |
| 6 | Seq_rnfC_540bp_fw | GACAAGGTAGTTGCTGGAGTTC | Sanger Sequencing: verification of pMTL83151*rnfC*-StrepII (6063 bp); *rnfC* binding | previous studies (Klask, C.-M.) |
| 7 | Seq_rnfC_658bp_rev | GGCCTACTACTTGCACTTTTGTAC | Sanger Sequencing: verification of pMTL83151*rnfC*-StrepII (6063 bp); *rnfC* binding | previous studies (Klask, C.-M.) |
| 8 | repH_dw_rev | CTCTAACGGCTTGATGTGTTGG | Sanger Sequencing: verification of pMTL83151*rnfC*-StrepII (6063 bp); pMTL83151 binding | previous studies (Klask, C.-M.) |
| 9 | pMTL83151_60bp_fw | CATGCGCTCCATCAAGAAGAG | Sanger Sequencing: verification of pMTL83151*rnfC*-StrepII (6063 bp); pMTL83151 binding | previous studies (Klask, C.-M.) |
| 10 | M13_rev | CAGGAAACAGCTATGAC | Commercial primer; bind to pMTL83151; verification of the *rnfC*-StrepII-insert (1740 bp) | IDT |
| 11 | M13_fw | GTAAAACGACGGCCAGT | Commercial primer; bind to pMTL83151; verification of the *rnfC*-StrepII-insert (1740 bp) | IDT |
| 12 | Clj_fdhA_fw | AGTGCAGCGTATTCGTAAGG | Clostridial strain *fdhA* specificity primer; binding to *fdhA* on the gDNA; product 500 bp | IDT |
| 13 | Clj_fdhA_rv | TAATGAGCCACGTCGTGTTG | Clostridial strain *fdhA* specificity primer; binding to *fdhA* on the gDNA; product 500 bp | IDT |

### Supplemental table 2: List of the strains used in this study

| No.: | Strain name: | Genotype: | Reference: |
| --- | --- | --- | --- |
| 1 | *Escherichia coli* TOP10 | F-*mcrA* Δ(*mrr-hsd* RMS-*mcr* BC) Φ80*LacZ* ΔM15 Δ*Lac* X74 *rec* A1 *ara* Δ139 Δ(*ara-leu* ) 7697 *gal* U *gal* K *rps* L (StrR) *end* A1 *nup* G | Thermo Fisher Scientific |
| 2 | *Escherichia coli* ST18 | S17 λpir Δ*hemA* | Thoma, S. and Schobert, M. 2009 |
| 3 | *Clostridium ljungdahlii* | DSM 13528 | DSMZ, Braunschweig |
| | *Escherichia coli* Top10pMTL83151 | *E. coli* Top10 harboring the plasmid pMTL83151 | This study; pMTL83151 from the pMTL80000 system (Heap *et al.* 2009) |
| 4 | *Escherichia coli* Top10pMTL83151*rnfC* -StrepII | *E. coli* Top10 harboring the plasmid pMTL83151*rnfC* -StrepII | This study; backbone based on pMTL83151 from the pMTL80000 system (Heap *et al.* 2009) |
| 5 | *Escherichia coli* ST18 Top10pMTL83151 | *E. coli* ST18 harboring the plasmid pMTL83151 | This study; pMTL83151 from the pMTL80000 system (Heap *et al.* 2009) |
| 6 | *Escherichia coli* ST18 Top10pMTL83151*rnfC* -StrepII | *E. coli* ST18 harboring the plasmid pMTL83151*rnfC* -StrepII | This study; backbone based on pMTL83151 from the pMTL80000 system (Heap *et al.* 2009) |
| 7 | *Clostridium ljungdahlii* pMTL83151 | *Clostridium ljungdahlii* DSM 13528 harboring the plasmid pMTL83151 | This study; pMTL83151 from the pMTL80000 system (Heap *et al.* 2009) |
| 8 | *Clostridium ljungdahlii* pMTL83151*rnfC* -StrepII | *Clostridium ljungdahlii* DSM 13528 harboring the plasmid pMTL83151*rnfC* -StrepII | This study; backbone based on pMTL83151 from the pMTL80000 system (Heap *et al.* 2009) |

Supplemental table 3: List of the primary antibodies used in this study

| No.: | Antibody name: | Target protein: | Target peptide sequence/region: | Reference: |
| --- | --- | --- | --- | --- |
| 1 | #1 (REN-KSF) | RnfC (CLJU_c11360) | KSFRGGVHPDDSKKYTANK | Davids Biotechnologie GmbH (Regensburg, Germany) |
| 2 | #10 (REN-SED) | AdhE1 (CLJU_c16510) | SEDKFYATLDKMSELAFDD | Davids Biotechnologie GmbH (Regensburg, Germany) |
| 3 | #14 (REN-DGR) | Hcp (CLJU_c27260) | DGRAKSRDYYTEFASKLPKD | Davids Biotechnologie GmbH (Regensburg, Germany) |
| 4 | #18 (REN-AHF) | PflB1 (CLJU_c11830) | AHFTSLDKSIQDDIIKRTEH | Davids Biotechnologie GmbH (Regensburg, Germany) |
| 5 | #21 (REN-KLG) | predicted nitrate reductase NADH oxidase (CLJU_c23710) | KLGVKAEKLLVDEANNPKE | Davids Biotechnologie GmbH (Regensburg, Germany) |
| 6 | #22 (REN-KRF) | RnfB (CLJU_c11410) | KRFAMEVNPLVDLVEDVLPK | Davids Biotechnologie GmbH (Regensburg, Germany) |
| 7 | ATPD | ATP synthase | Subunit D | V. Müller`s lab, University of Frankfurt, Germany |
